# Dual-Color Fluorescence Cross-Correlation Spectroscopy for Quantifying Cargo Loading and Heterogeneity in Lipid Nanoparticles

**DOI:** 10.64898/2026.11.28.769873

**Authors:** Sarah Goddaer, Lucas Oorlynck, Helena Vanluchene, Jonie Verdonck, Herlinde De Keersmaecker, Weiran Li, Filip Strubbe, Stefaan C. De Smedt, Kevin Braeckmans, Katrien Remaut

**Affiliations:** Lab of General Biochemistry and Physical Pharmacy, Faculty of Pharmaceutical Sciences, Ghent University, Ghent, Belgium; Department of Electronics and Information Systems, Ghent University, Ghent, Belgium; NanoMedicine Centre, Ghent, Belgium

**Keywords:** Lipid nanoparticles, Fluorescence cross-correlation spectroscopy, Nanoparticle characterization, Nucleic acid therapy, Heterogeneity

## Abstract

Lipid nanoparticles (LNPs) are essential carriers for non-viral nucleic acid delivery, yet quantitative insight into their cargo loading and population heterogeneity remains limited. Standard characterization methods, such as dynamic light scattering, electron microscopy, and RiboGreen assays, fail to non-invasively assess encapsulation efficiency or distinguish between loaded and empty particles in solution. Here, we present a dual-color fluorescence cross-correlation spectroscopy (FCCS) approach for ensemble-level quantification of LNP cargo distribution. By fluorescent labeling both lipid and nucleic acid components, FCCS enables co-diffusion analysis to simultaneously determine particle size, nucleic acid loading, and the fraction of loaded versus empty particles within heterogeneous populations. This method was applied across diverse formulations, systematically varying ionizable lipid composition, PEG-lipid content, N/P ratio, and incorporating multiple nucleic acid cargos, including mRNA, siRNA, and plasmid DNA. In mRNA-loaded LNPs, we quantified an average of 2–5 molecules per particle, with empty particle fractions ranging from 20% to 70%. Reducing PEG-lipid content or N/P ratio increased mRNA payload but did not substantially reduce the fraction of empty particles. Extending the analysis to siRNA and pDNA revealed an inverse correlation between cargo size and loading capacity. Notably, siRNA, being smaller cargo, provided greater analytical resolution, revealing more pronounced formulation-dependent effects on the average loading efficiency compared to mRNA. Together, these findings establish FCCS as a robust, precise and scalable tool for quantifying LNP loading and heterogeneity, offering mechanistic insights that guide the rational design of next-generation nucleic acid delivery systems.

## Introduction

Lipid nanoparticles (LNPs) have emerged as a leading non-viral delivery system for nucleic acid therapeutics, offering a modular and scalable platform for drug formulation. Their clinical relevance was first demonstrated in 2018 with the FDA approval of a siRNA-based therapy encapsulated in LNPs for treating hereditary transthyretin-mediated amyloidosis (Urits et al., 2020). Shortly after, the rapid and global development of mRNA vaccines, including Comirnaty (Pfizer/BioNTech) (Polack et al., 2020) and Spikevax (Moderna) (Anderson Evan et al., 2020), further underscored their potential for efficient nucleic acid delivery. These advances have expanded the role of LNPs in gene therapy and vaccination, supporting the development of new therapeutics across a range of nucleic acid-based treatments.

Despite this success, the full potential of LNPs remains constrained by key challenges in their design and performance. Inventive formulation strategies have improved stability and delivery efficiency, yet hurdles such as targeted delivery, endosomal escape and transfection efficiency continue to limit their effectiveness (Chatterjee et al., 2024; Taghdiri & Mussolino, 2024). Also, the relationship between LNP’s physicochemical attributes (size, charge and cargo loading) and their functional performance remains obscure, partially due to the fact that most existing analytical methods do not account for heterogeneity in particle formulations (Li et al., 2022). This heterogeneity includes the variability in mRNA loading between individual nanoparticles, as well as the presence of empty particles, which may be a key source of variable delivery outcomes that is often overlooked. There is thus an urgent need for advanced analytical approaches to answer crucial questions like how many nucleic acid molecules ‘fit’ into a single LNP, how nucleic acid length and identity influence these numbers and how the cargo loading relates to LNP size and composition

To date, LNP characterization has focused primarily on key attributes such as size, encapsulation efficiency, and morphology, which are hypothesized to be closely linked to transfection performance and are routinely used to guide formulation development (Nogueira et al., 2024). Standard methods such as dynamic light scattering (DLS), Ribogreen assays, and transmission electron microscopy (TEM) have been instrumental in shaping our understanding of nanoparticle design, but they each exhibit significant limitations when it comes to resolving the molecular details of LNP heterogeneity. While DLS provides an overall size distribution, it lacks the resolution to accurately distinguish overlapping populations in polydisperse samples, making it incapable of differentiating between loaded and empty particles. Moreover, DLS offers no molecular specificity, excluding any insight into cargo content. TEM, although capable of visualizing individual particles, is inherently low-throughput and labor-intensive. It requires extensive sample preparation, including drying, staining, or freezing steps, which may introduce structural artifacts and preclude measurements under native solution conditions. Also, TEM mostly offers qualitative insights into particle heterogeneity (empty vs loaded) but lacks proper quantification of nucleic acid loading per particle. Ribogreen assays, commonly used to estimate encapsulation efficiency, yield bulk-averaged measurements that obscure particle-to-particle variability and cannot detect subpopulations devoid of cargo. Consequently, these methods offer an incomplete picture of LNP formulations, failing to resolve particle heterogeneity in a simple fashion.

A more granular understanding of LNP populations, particularly the quantification of mRNA molecules per nanoparticle and the distribution of payload across the formulation, is essential for rational nanocarrier design. The number of nucleic acid strands encapsulated per particle directly impacts key performance indicators, such as transfection efficiency and dose potency (Li et al., 2022). A high proportion of empty particles may dilute the effective dose, reducing biological response, while excessive loading in a subset of particles can exacerbate toxicity or trigger immune responses (Wang et al., 2024). The need for accurate single-particle resolution becomes even more pronounced in emerging applications such as gene editing, where precise control over the stoichiometry of guide RNA and Cas9 mRNA is crucial to ensure efficient co-delivery and effective complex formation in each target cell (Kazemian et al., 2022; Truong et al., 2026) . Therefore, resolving particle-to-particle variability in loading is not merely a matter of academic interest. It is a critical prerequisite for engineering next-generation LNPs with predictable, safe, and effective clinical performance. Nevertheless, most conventional and aforementioned characterization methods fail to capture this nanoparticle heterogeneity, thereby limiting mechanistic insight and potentially skewing the assessment of formulation quality.

Recognizing the limitations of current analytical methods, several research groups have sought to address the need for a more detailed characterization of LNP populations. Cui et al. underscored the importance of mRNA content per LNP as a key determinant of enhanced functional delivery (Cui et al., 2022). Other studies have similarly aimed to elucidate the relationship between transfection efficiency and mRNA loading, employing various indirect estimation techniques. Some approaches infer mRNA content by correlating LNP size with known theoretical molecular volumes, as derived from cryo-TEM images (Cheng et al., 2023), or number-averaged diameters obtained via DLS (Carrasco et al., 2021), leading to estimates ranging from one to 30 mRNA molecules per LNP. Alternative methodologies, such as size-exclusion chromatography coupled with dual-angle light scattering (Liau et al., 2024), or density contrast analytical ultracentrifugation (DCAU) (Bepperling & Richter, 2023), have yielded narrower estimates around seven molecules per particle. However, most of these techniques rely on indirect calculations and assumptions to infer cargo content, limiting their accuracy and resolution. Moreover, they cannot discriminate between loaded and empty particles within the same formulation, thereby omitting a critical dimension of LNP heterogeneity.

These limitations can be mitigated by employing fluorescence-based techniques that enable direct visualization of both LNPs and their therapeutic cargo. A proof-of-concept study demonstrated that single-particle tracking, combined with Cy5-labeled plasmid DNA (pDNA), allowed for the quantification of 6 to 14 pDNA molecules per lipoplex carrier (Zagato et al., 2018). More recently, researchers have shown that simultaneous labeling of both the cargo and the LNP itself enables precise quantification of payload distribution or the detection of empty particles (Geng et al., 2023; Li et al., 2022; Münter et al., 2024; Sych et al., 2024). For instance, Münter et al. (2024) employed basic fluorescence microscopy with colocalization analysis of immobilized, fluorescently labeled nucleic acids and LNPs to estimate a fraction of less than 20% empty nanoparticles. Similarly, Sych et al. used a dual-labeling fluctuation cross-correlation spectroscopy (FCCS) strategy to show that up to 70% of LNPs in a formulation lacked nucleic acid cargo, although their approach did not resolve the number of strands per loaded particle (Sych et al., 2024). Despite these advances, to the best of our knowledge, only a single group has quantified both the average number of mRNA molecules per LNP and the fraction of empty nanoparticles, using a single-molecule spectroscopy technique coupled with fluorescence coincidence analysis (Li et al., 2022), or chromatography (Li et al., 2024). However, these methods rely on complex multicolor assays and advanced analytical algorithms for fluorescence deconvolution and coincidence detection, which can complicate data interpretation and limit scalability. This underscores the need for a more accessible, robust, and broadly applicable strategy.

To overcome the limitations of conventional and indirect analytical methods, we introduce dual-color FCCS as a robust, quantitative tool for characterizing LNP populations under native solution conditions. By co-labeling both the lipid components and nucleic acid cargo, FCCS detects co-diffusing fluorescent signals that enable the simultaneous quantification of particle size, concentration, cargo distribution, and loading efficiency within a single measurement. In contrast to conventional methods, such as DLS, Ribogreen assays, and TEM, FCCS offers direct insight into LNP heterogeneity. Unlike non-fluorescent indirect techniques based on light scattering, analytical ultracentrifugation, or theoretical estimation, FCCS does not infer cargo content from assumptions but measures it directly. Notably, the implementation is highly scalable, with measurements performed in 96-well plates, a runtime of approximately one minute per replicate, and streamlined automated data analysis, facilitating high-throughput evaluation of entire formulation matrices. Moreover, it enables the detection and quantification of empty versus loaded particles, an essential parameter that even many advanced fluorescence-based methods fail to robustly resolve simultaneously with mRNA payload, size and concentration. This makes FCCS uniquely positioned to fill a critical analytical gap, offering a multiparametric, scalable and accurate picture of nanoparticle heterogeneity.

In this study, we leverage FCCS to systematically explore how various formulation parameters, including cargo type, lipid composition, lipid-mRNA NP ratios, and production methods influence the number of mRNA molecules per LNP and the distribution of payloads across the nanoparticle population. By providing a detailed and mechanistic view of LNP cargo heterogeneity, this strategy aims to support the rational design of next-generation delivery systems thereby enhancing their efficacy and therapeutic potential.

## Materials and Methods

### Lipids

The ionizable lipids 1,1′-[[2-[4-[2-[[2-[*bis*(2-hydroxydodecyl)amino]ethyl](2-hydroxydodecyl)amino]ethyl]-1-piperazinyl]ethyl]imino]*bis*-2-dodecanol (C12-200) and N,N-dimethyl-2,2-di-(9Z,12Z)-9,12-octadecadien-1-yl-1,3-dioxolane-4-ethanamine (DLin-KC2-DMA) were purchased from Cayman Chemical (Ann Arbor, MI, USA). 8-[(2-hydroxyethyl)[6-oxo-6-(undecyloxy)hexyl]amino]-octanoic acid, 1-octylnonyl ester (SM-102) and 2-hexyl-decanoic acid, 1,1’-[[(4-hydroxybutyl)imino]di-6,1-hexanediyl] ester (ALC-0315) were purchased from BroadPharm (San Diego, CA, USA). 4-(dimethylamino)-butanoic acid, (10Z,13Z)-1-(9Z,12Z)-9,12-octadecadien-1-yl-10,13-nonadecadien-1-yl ester (Dlin-MC3-DMA) was purchased from MedChemExpress (Monmouth Junction, NJ, USA). The ionizable S-Ac7-DOG lipid was kindly received from Prof. Bruno De Geest (De Lombaerde et al., 2024). The lipids 1,2-distearoyl-*sn*-glycero-3-phosphatidylcholine (DSPC), 1,2-dioleoyl-n-glycero-3-phosphoethanolamine (DOPE), cholesterol and α-[(2R)-2,3-*bis*[(1-oxotetradecyl)oxy]propyl]-ω-methoxy-poly(oxy-1,2-ethanediyl) (DMG-PEG) were purchased from Avanti Polar Lipids (Alabaster, AL, USA). The DiO lipid dye was purchased from Invitrogen (Waltham MA, USA).

### Fluorescent Labeling of Nucleic Acids

Firefly Luciferase mRNA (5’mo-U; L-7202) and gWIZ GFP-pDNA (P040400) were purchased from Trilink (San Diego, CA, USA) and Genlantis, respectively. Cy5-siRNA (7448376) was purchased from Eurogentec (Seraing, Belgium) and self-amplifying mRNA (saRNA) was developed in-house as described by Vanluchene et al. (2024). All nucleic acids were fluorescently labeled using a 0.5:1 (v:w) ratio of Label IT Reagent to nucleic acid, following the manufacturer’s instructions on the Label IT Nucleic Acid Labeling Kit (Cy5, MIR3700; Mirus Bio, Madison, WI, USA). The concentration of the nucleic acids was determined by measuring the absorbance at 260 nm (Nanodrop 2000, Thermofisher) and diluted to 1µg/µl.

### Lipid Nanoparticle Formulations and Characterization

LNPs were formulated via microfluidic mixing using the NanoAssemblr Spark™ system (Precision Nanosystems, Vancouver, Canada). One part ethanol phase (containing lipids) was mixed with two parts aqueous phase (containing nucleic acid cargo). The ethanol phase comprised the ionizable lipid, helper lipid, cholesterol and PEG lipid at specific molar ratios. The composition of all LNPs used in this study can be found in **Supplementary Table S1**. Additionally, 0.5 mol% of lipophilic dye DiO was added to this phase, to visualize the particles during the FCCS measurements. The aqueous phase contained 10 µg nucleic acid dissolved in 50 mM sodium acetate buffer (pH 4). Unless explicitly indicated in **Supplementary Table S1**, N/P ratio was 6. The particles subjected to dialysis were dialyzed for 20 hours against Tris buffer (20 mM; pH 7.4). Particle size, uniformity and surface charge were measured in HEPES buffer (20mM; pH 7.4) as the number mean average, polydispersity index (PDI) and Zèta potential via dynamic light scattering (Zetasizer Nano ZS ZEN3600, Malvern Instruments). The characteristics of all LNPs used in this study can be found in **Supplementary Table S2**. The traditional Ribogreen assay could not be performed as the green fluorescent DiO label interferes with the Ribogreen reagent’s readout. All LNPs were stored in Tris buffer (pH 7.4) at 4 °C and used within 5 days.

### Sample Preparation for FCCS

All FCCS measurements were conducted in a black 96-well plate with a glass bottom (655892, Greiner, Kremsmünster, Austria), selected for its low autofluorescence properties. Each well contained 4 µL of intact LNPs diluted in PBS to a final volume of 50 µL (∼5 nM mRNA content). To determine the nucleic acid content within the LNPs, 8 µL of 1% Triton X-100 (T-8787, Sigma-Aldrich, Saint Louis, MO, USA) was added to 4 µL of LNPs. The mixture was vortexed for 10 s and incubated at 37°C for 10 min to ensure complete nanoparticle disruption. Following incubation, 38 µl of PBS was added to achieve the same final assay concentration as intact LNPs before transferring the sample to the well.

### FCCS Measurements

FCCS measurements were performed using a Nikon confocal microscope equipped with a 60X water immersion objective (NA 1.42) at 25°C. Samples were measured in a 96-well plate, with a glass bottom of 175 ± 15 µm thickness. The objective’s correction collar was adjusted before each experiment to maximize the signal intensity.

Fluorescence excitation was performed using a 640 nm laser for Cy5-labeled nucleic acids and a 488 nm laser for DiO-labeled lipids. After loading 50 µl of the sample into the well, fluorescence time traces were recorded for 60 s 20 µm deep in the sample. Signals were detected using a dual detector unit and a time-correlated single-photon counting (TCSPC) module (PicoHarp 3000, PicoQuant GmbH). All data acquisition was performed via SymPhoTime 64 software (PicoQuant GmbH). Each measurement was repeated three times, and raw time traces for the red (Cy5) and green (DiO) signals were stored for further analysis. Before each experiment, Alexa Fluor 647 (330 µm²/s; 30 nM) and Rhodamine 110 (470 µm²/s; 30 nM) were used to calibrate the red and green detection volumes, respectively. Rhodamine 110 was also used to calibrate their overlap (cross-correlation detection volume), ensuring consistent spatial alignment.

### FCCS Data Analysis

Data analysis was conducted in several phases. Firstly, raw time traces were analyzed by generating experimental autocorrelation and cross-correlation curves via PicoQuant SymPhoTime 64 analysis software equations and calculations. Secondly, they were fitted to a Triplet state diffusion model (Triplet; Picoquant) to extract key parameters such as sample concentration and diffusion coefficient. Thirdly, downstream calculations for the quantification of particle heterogeneity and their cargo distribution were done with Microsoft Excel.

### Autocorrelation and cross-correlation functions

For each fluorescence detection channel, an autocorrelation curve was generated to quantify the temporal fluctuations in fluorescence intensity. The autocorrelation function (*G*(*τ*)) was computed separately for the red (*G_r_*(*τ*)) and green (*G_g_*(*τ*)) fluorescence channels using:

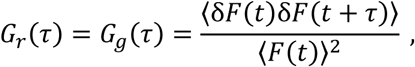

where *F*(*t*) represents the fluorescence intensity at time *t*, δ*F*(*t*) = *F*(*t*) − ⟨*F*(*t*)⟩ denotes fluctuations from the mean intensity 〈*F*(*t*)〉 and *τ* is the time lag.

To assess the degree of double-labeled diffusion however, the cross-correlation function (*G_c_*(*τ*)) quantifies the similarity between fluorescence intensity fluctuations from two detection channels:

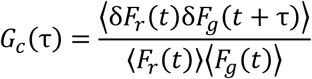

The magnitude of *G_c_*(*τ*) provides insight into what extent red-labeled nucleic acids and green-labeled lipids remain associated as LNPs in solution.

### Curve fitting and model parameters

All three correlation curves (*G_r_*(*τ*), *G_g_*(*τ*) and *G_c_*(*τ*)) were fitted using a model that accounts for both the presence of a dark triplet state and diffusion dynamics:

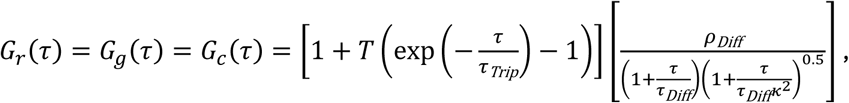

where two expressions contribute to *G*(*τ*). Firstly, *T* represents the contribution of molecules in the dark triplet state, with *τ_Trip_* its lifetime. Secondly, *ρ_Diff_* represents the contribution of the diffusing molecules and *τ_Diff_* their diffusion time. *κ* = *z*_0_/*w*_0_ describes the axial-to-radial ratio of the detection volume, which is approximated by a 3-D Gaussian profile. Fitting of *G_r_*(*τ*), *G_g_*(*τ*) and *G_c_*(*τ*) leads to three fitted curves in total per sample.

From each of these three fitted correlation curves, key parameters were extracted, namely the average number of fluorescent particles *AC_r_*, *AC_g_*, *CC* within the detection volume and their diffusion coefficient *D*:

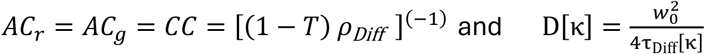

*D* relates the particle’s Brownian motion to its characteristic *τ*_Diff_. Further, the equivalent spherical hydrodynamic nanoparticle size can be calculated from the Stokes-Einstein equation, *D* = (*k_B_* ∗ *T_A_*)/(6*πηr*), where *k_B_* is the Boltzmann constant, *T_A_* the absolute temperature of the solution, *η* the solution’s dynamic viscosity, and *r* the particle radius.

All fitting procedures were performed in SymPhoTime 64 (PicoQuant GmbH), and extracted parameters were exported for downstream calculations in Microsoft Excel.

### Quantification of detected particle numbers

The particles within the confocal detection volume are a combination of single red-labeled species (free nucleic acids), single green-labeled species (labeled lipids and empty LNPs) and double-labeled species (LNPs containing nucleic acids) (Error! Reference source not found.**1**).

We define *AC_r_* and *AC_g_* as the total number of red and green species quantified from the red and green autocorrelation curves, respectively:

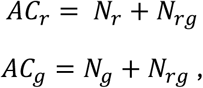

where *N_r_* and *N_g_* are the number of single-labeled particles and *N_rg_* represents the dual-labeled particles.

Furthermore, we define *CC* as the total number of particles calculated from the cross-correlation curve, which can be expressed in terms of *N_r_*, *N_g_* and *N_rg_* as follows:

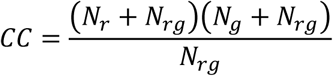

From this equation, *N_r_*, *N_g_* and *N_rg_* can be calculated using simple arithmetic operations.

### Determination of cargo distribution

To quantify the number of nucleic acids per LNP two samples were used, namely intact LNPs (*LNP_intact_*) and dissociated LNPs (*LNP_diss_*) obtained after Triton X-100 incubation. The average number of cargo molecules per LNP is then calculated from :

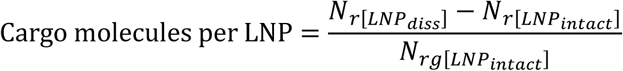

where *N_r_*_[*LNPdiss*]_ denotes the red-labeled species in the dissociated LNP sample, *N_r_*_[*LNPintact*]_ refers to the red-labeled species in the intact LNP sample, and *N_rg_*_[*LNPintact*]_ represents the dual-labeled species in the intact LNP sample.

The fraction of LNPs that did not encapsulate nucleic acid was determined based on the proportion of single-labeled green particles relative to the total intact LNP population:

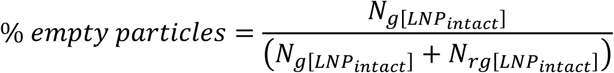

## Results

The central goal of this study is to establish FCCS as a robust, quantitative tool for resolving LNP heterogeneity. While conventional techniques provide only indirect or no metrics of cargo encapsulation, FCCS offers a direct, dual-labeled framework. By utilizing red-labeled cargo molecules and green-labeled lipids, we distinguished free mRNA, empty LNPs, and fully loaded nanoparticles within various formulations. This approach enabled the precise determination of the fraction of empty LNPs and the number of encapsulated cargo molecules per particle, providing a comparative analysis across different formulations to evaluate FCCS as a quantitative tool for nanoparticle characterization. We structured our results into four main sections: (1) Detection limits for mRNA and LNPs in dual-color FCCS, (2) quantitative validation of FCCS for assessing LNP loading efficiency, (3) effect of formulation parameters on mRNA loading in LNPs, and (4) impact of nucleic acid cargo type on LNP loading capacity.

### 1. Detection Limits for mRNA and LNPs in Dual-Color FCCS

To establish the quantitative reliability of FCCS for LNP characterization, we first defined the optimal concentration range for 60-second measurements and confirmed the distinct diffusion behavior of free versus encapsulated mRNA molecules (**Figure 2**).

**Figure 1.**
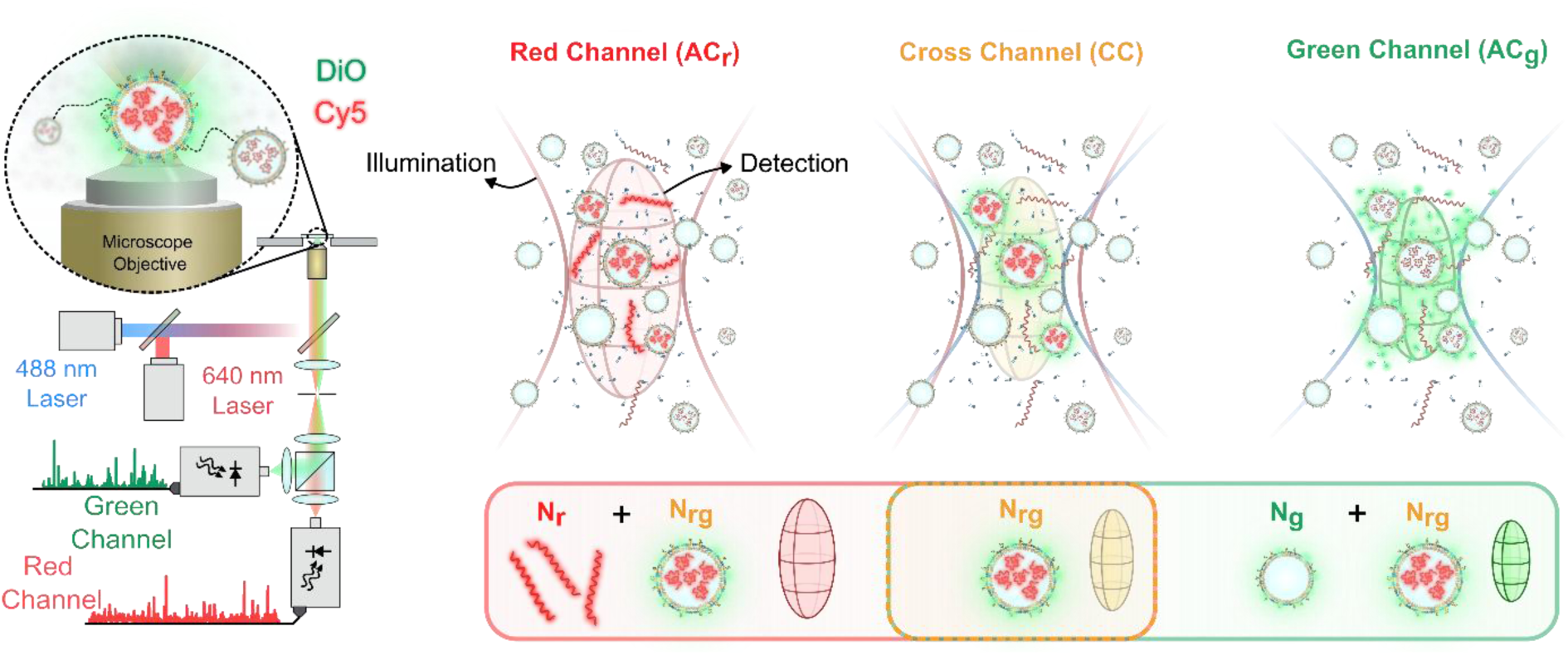
Schematic representation of the FCCS setup and the red channel, green channel of cross channel that detect red-labeled species (Nr and Nrg), green labeled species (Ng and Nrg) or double-labeled species (Nrg) respectively.

**Figure 2.**
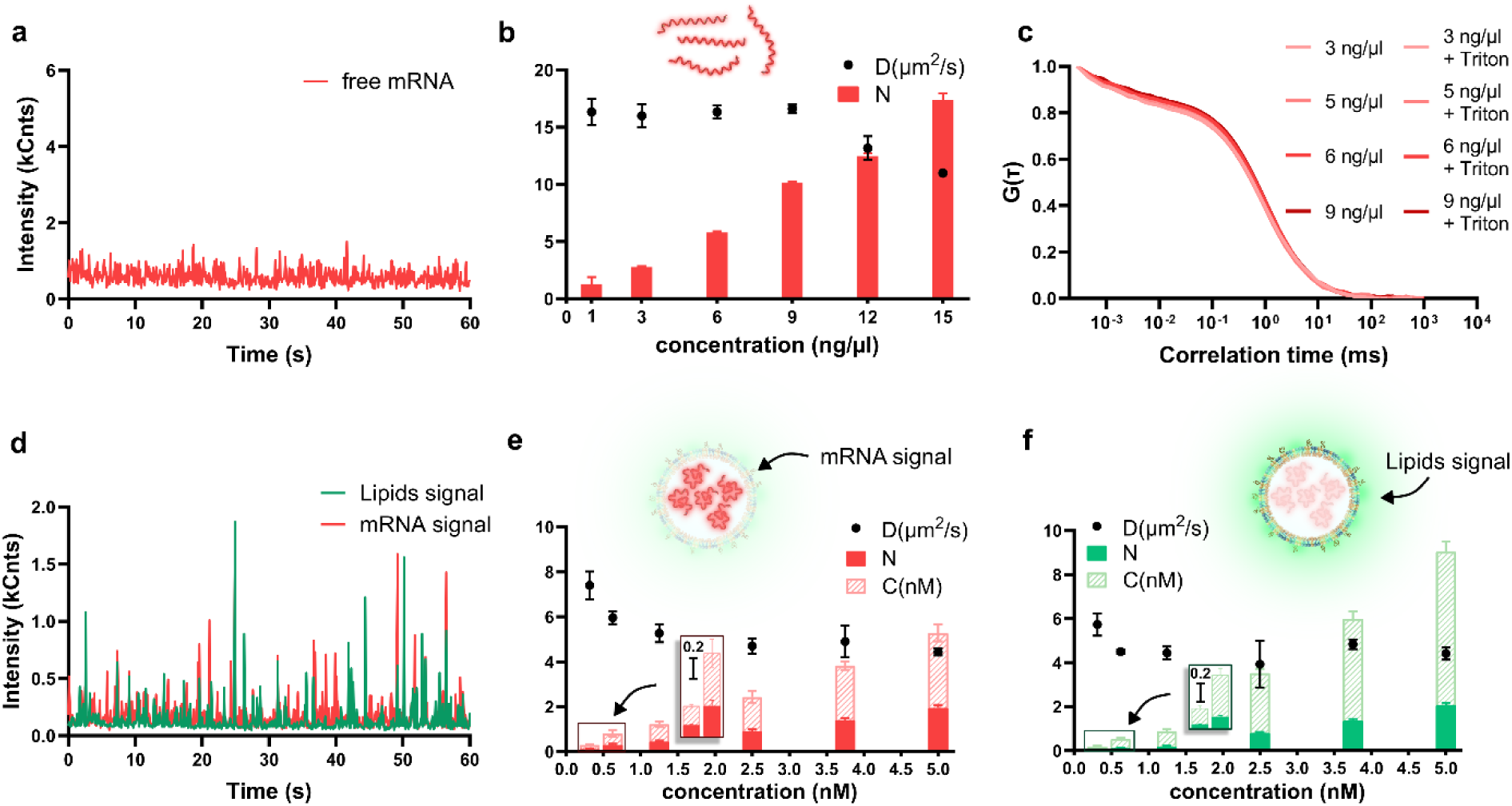
(a) Fluorescence intensity signal over time (60 s) for free mRNA and (b) diffusion coefficient (D) and average number of molecules (N) observed in the detection volume over a concentration range for free mRNA. (c) Normalized autocorrelation curves across the linear range for the free mRNA. (d) Fluorescence intensity signal over 60 s for mRNA-containing LNPs. (e) Diffusion coefficient (D) and average number of molecules (N) observed in the detection volume over a concentration range for LNPs with a distinct mRNA signal in red and (f) lipid signal in green.

Time-trace peak analysis for free, unencapsulated Cy5-labeled mRNA (**Figure 2a**) revealed minor signal fluctuation in the red channel, which confirms earlier findings (Zhang et al., 2018). Next, the effect of sample concentration on FCCS robustness was assessed by analyzing the diffusion behavior of naked mRNA (**Figure 2b**). Within the range of 1–9 ng/μl, the diffusion coefficient D remained stable at approximately 16 µm²/s, indicating consistent diffusional behavior. Outside this range, deviations in D were observed, likely due to inaccurate single-molecule signal quantification at higher concentrations. Importantly, across the 3–9 ng/μl interval, the number of detected molecules N increased proportionally with concentration and the absolute values closely matched the expected molecular counts, confirming the quantitative accuracy of FCCS in both relative and absolute terms. The reproducibility of these measurements was further confirmed by the near-complete overlap of normalized autocorrelation curves across this concentration range (**Figure 2c**).

Next, we optimized FCCS detection for mRNA-loaded LNPs using a standard formulation, hereafter referred to as C12 LNP (C12-200:DSPC:Cholesterol:PEG; 50:10:38.5:1.5; **Supplementary Table S1**). These dual-labeled nanoparticles (DiO, lipid phase, green channel; Cy5, mRNA cargo, red channel) allow independent assessment of the distinct diffusional properties of both mRNA and lipid components (**Figure 2d-f**). Here, substantial signal fluctuation in the red channel was recorded, consistent with multiple mRNA molecules being co-encapsulated within our standard LNPs (**Figure 2d**). Substantial green signal fluctuations were indicative of the DiO-labeled lipids’ diffusional behavior. Notably, high temporal overlap of red and green peaks indicated that the majority of Cy5-labeled mRNA was successfully encapsulated. The stable fluorescence intensity over the 60-second measurement confirmed minimal photobleaching. Additionally, the appearance of high intense fluorescent peaks of encapsulated mRNA compared to free mRNA ruled out fluorophore quenching upon loading. It should be noted that when mRNA was labeled with Mirus Fluorescent Protein (MFP) instead of Cy5, we did observe fluorophore quenching after encapsulation in an LNP system, as shown in **Supplementary Figure S1** by the markedly lower fluorescence intensity fluctuations of MFP-labeled mRNA when encapsulated compared to its free form in solution.

As expected, encapsulated mRNA exhibited a substantially lower D than its free counterpart, reflecting the increased hydrodynamic radius of LNPs (**Figure 2e**). **Figure 2f** showed that the lipid component exhibited a similar D as the mRNA component in **Figure 2e**, indicating that both channels represent particles of the same size, namely mRNA encapsulated LNPs. For these LNPs, D remained stable at concentrations between 2.5 and 5 nM. Also, N increased proportionally with concentration increase, similar to the naked mRNA experiment, indicating that the optimal LNP concentration range for FCCS was 2.5–5 nM (**Figure 2e, f**). Beyond this range, the high brightness of densely labeled LNPs resulted in excessive number of bright particles in the detection volume, causing detector saturation. Interestingly, we consistently observed a greater number of particles (N) and concentration (nM) in the green lipid channel (**Figure 2f**) than in the red mRNA channel (**Figure 2e**), suggesting the presence of empty LNPs. Together, these initial results support the use of FCCS as a reliable and sensitive method to characterize LNPs under native conditions. Within these defined concentration ranges, the technique provided consistent diffusion values and accurate particle quantification for both free and encapsulated mRNA. These assessments offered a solid basis for further LNP heterogeneity analysis.

### 2. Quantitative Validation of FCCS for Assessment of LNP Loading Efficiency

To quantitatively determine mRNA loading efficiency in LNPs, we applied a dual-sample strategy using our standard C12 LNP formulation. One sample consisted of 5 nM intact LNPs in buffer, prepared via microfluidic mixing without further purification to obtain a physiologically relevant mixture of loaded LNPs, empty LNPs, and unencapsulated mRNA (**Figure 3a**). The second sample is the same mixture but additionally treated with Triton X-100 to release individual mRNA, lipid, and DiO dye molecules into solution (**Figure 3b**). Both samples were measured in triplicate for 60 seconds, and the resulting data were processed in parallel according to the FCCS analysis workflow detailed in the **Methods section**.

**Figure 3.**
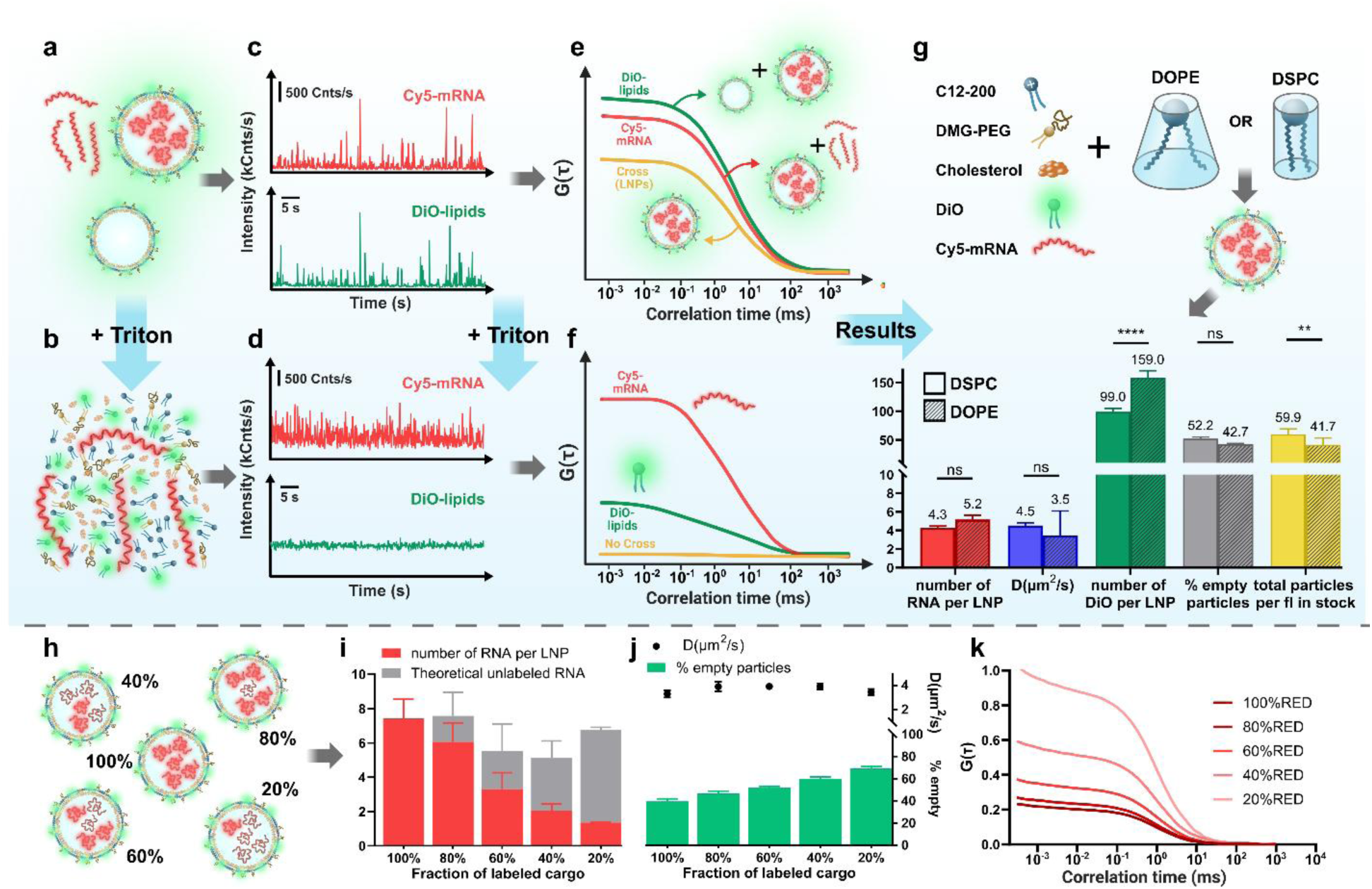
FCCS analytical workflow for quantitative LNP characterization. (a) Intact LNP sample produced via microfluidic mixing. (b) Dissociated LNPs after Triton X-100 incubation. 60-second time traces were recorded for the (c) LNP sample and (d) Triton incubated sample, from which (e, f) auto- and cross-correlation curves were calculated. (g) Comparison of a C12 DSPC and DOPE LNP for all calculated quantitative results. (h) Representation of varying percentage labeled-to-unlabeled cargo C12 LNP. (i, j) Comparison of LNPs with distinct fractions of labeled cargo, and (k) autocorrelation curves of the released mRNA after Triton incubation for the respective LNPs (p < 0.01**, p < 0.0001****; ns.= not significant; n=3).

In short, 60-second fluorescence time traces were acquired for the red (mRNA) and green (lipids) channels (**Figure 3c, d**). In intact samples, time traces exhibited prominent, synchronous peaks across both channels, consistent with intact LNPs containing both DiO and labeled mRNA (**Figure 3c**). In contrast, dissociated samples displayed elevated baselines with smaller, uncorrelated intensity fluctuations, reflecting the increased abundance and reduced size of free fluorescent mRNA and DiO molecules (**Figure 3d**). These time traces were used to calculate red autocorrelation (*AC_r_*), green autocorrelation (*AC_g_*) and cross-correlation (*CC*) curves (**Figure 3e, f**). In the intact LNP samples, *AC_r_* represents the Cy5-labeled mRNA, *AC_g_* represents the DiO-labeled lipid signal, and *CC* refers to the co-diffusion of both species corresponding to loaded LNPs (**Figure 3e**). In contrast, in the Triton-dissociated LNP samples, *AC_r_* and *AC_g_* reflect freely diffusing mRNA and lipids, respectively, while the absence of cross-correlation confirms the complete dissociation of mRNA from lipid particles (**Figure 3f**). Together, these correlation curves provide a detailed molecular fingerprint of the system under both intact and dissociated conditions, enabling robust discrimination between loaded LNPs, empty LNPs and free cargo. Consequently, parameter extraction from the correlation curves enabled quantification of diffusion coefficients, the number of mRNA or DiO molecules per LNP, the fraction of empty LNPs, and the total LNP count in each sample (**Figure 3g**).

To illustrate this workflow, we compared the C12 LNP containing DSPC as a helper lipid with a variant in which DSPC was replaced by DOPE (**Figure 3g**). The DOPE-containing LNPs exhibited a slower diffusion coefficient, consistent with a larger hydrodynamic size. This trend was confirmed with DLS measurements, although the difference in diffusion coefficient and size was smaller (**Supplementary Table S2**). This correlated with a significantly higher DiO dye count per particle in DOPE versus in DSPC-based LNPs, alongside a ∼20% reduction in particle number. These findings follow an expected trend: as particle size increases, more lipids, and thus more DiO molecules, are incorporated into each LNP, while the same total amount of lipid components is distributed among fewer particles.

FCCS analysis further revealed that the DSPC and DOPE formulations encapsulated an average of 4.3 (±0.2) and 5.2 (±0.4) mRNA molecules per LNP, respectively (**Figure 3g**), aligning well with values reported in recent studies for comparable LNP compositions (Bepperling & Richter, 2023; Carrasco et al., 2021; Gómez-Varela et al., 2021; Li et al., 2022; Liau et al., 2024; Zagato et al., 2018). Interestingly, DOPE-containing LNPs exhibited a reduced fraction of empty particles (43% vs. 52% for DSPC). While DSPC is widely used in clinical LNP formulations such as Onpattro and Spikevax, DOPE is known for its fusogenic properties that enhance endosomal escape and cytosolic mRNA release (Cheng & Lee, 2016; Lee et al., 2021; Mendonça et al., 2023). Our observation suggests that this improved transfection efficiency may, in part, also result from more homogeneous mRNA loading over the LNP population.

To further validate the robustness of FCCS-based quantification, we assessed the same C12 LNPs formulated with a constant total mRNA amount but varying proportions of Cy5-labeled and unlabeled mRNA (**Figure 3 h-k**). In LNPs formulated with 100% labeled mRNA (10 µg; N/P 6), an average of seven mRNA molecules per LNP was detected, with 40% of LNPs classified as empty. As the proportion of labeled to unlabeled mRNA decreased, the measured mRNA count per LNP declined accordingly, accompanied by an increase in the apparent number of empty LNPs. After Triton incubation, a proportional concentration decrease for the labeled mRNA was observed over the distinct LNPs (**Figure 3k**). These trends suggest that FCCS, as expected, detects only the labeled mRNA fraction, which can lead to an underestimation of mRNA content and an overestimation of empty particles in mixed-label populations. Notably, the diffusion coefficient remained constant across all labeling conditions (**Figure 3j**), underscoring the technique’s accuracy in capturing the size and diffusional behavior of LNPs irrespective of labeling fraction.

Together, these findings establish a comprehensive and reliable FCCS-based framework for quantifying mRNA loading efficiency and particle heterogeneity. By validating both the optimal concentration range and the performance of dual-labeled LNPs as a model system, we lay the foundation for precise, reproducible analyses across diverse formulations. Building on this platform, we next investigated how specific formulation parameters influence mRNA encapsulation and LNP loading properties.

### 3. Effect of Formulation Parameters on mRNA Loading in LNPs

Leveraging our optimized FCCS approach, we conducted a systematic investigation how key formulation parameters shape LNP loading capacity and mRNA encapsulation. Specifically, we evaluated the impact of ionizable lipid identity, PEG molar ratio, N/P ratio, and production method on four key metrics: average mRNA copies per LNP, the fraction of empty particles, the LNP size (according to diffusion coefficient D), and total particle concentration (**Figure 4**).

**Figure 4.**
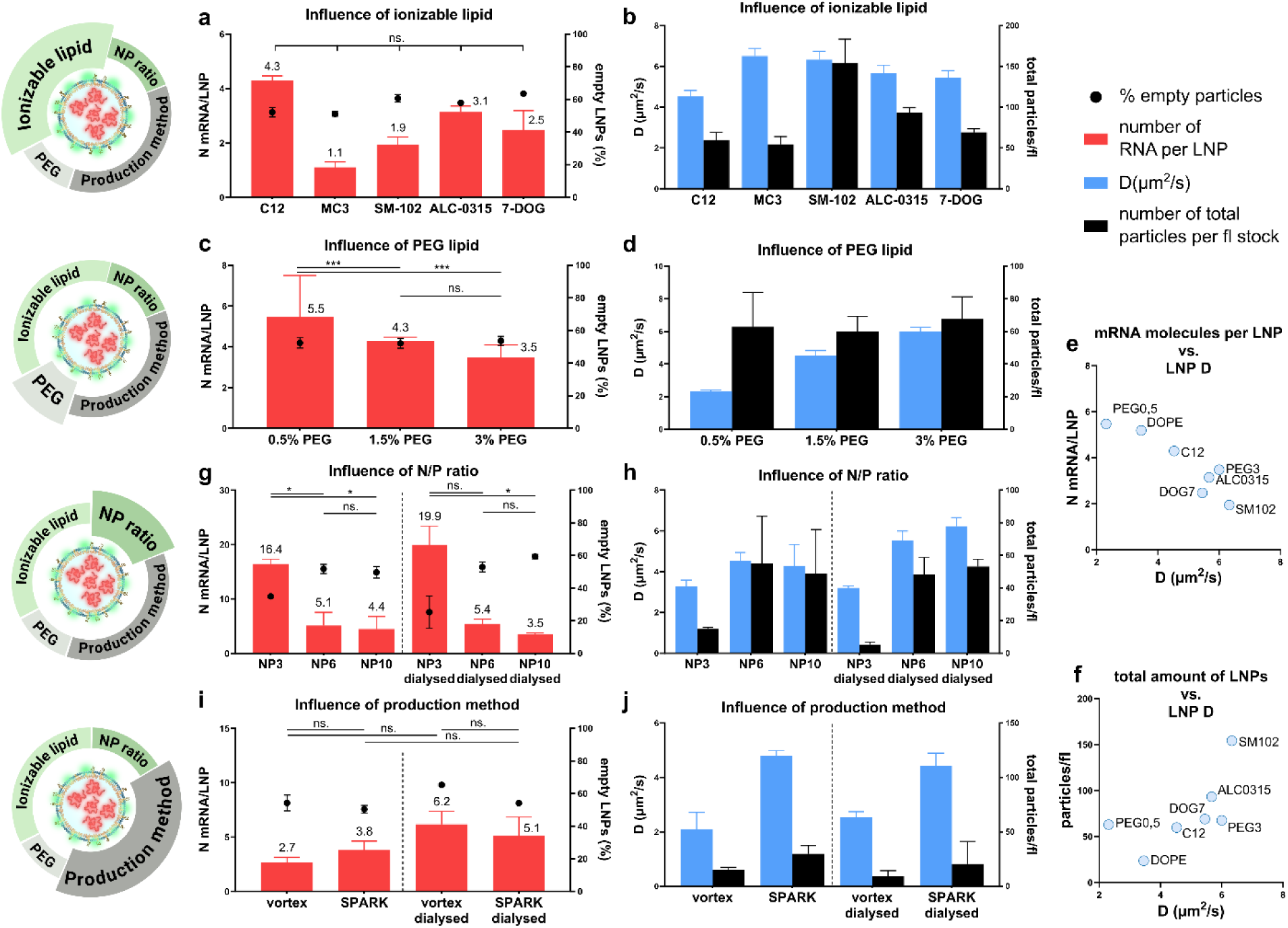
Influence of formulation parameters such as (a, b) ionizable lipid identity, (c, d) PEG content, (g, h) N/P ratio and (i, j) production method, on number of mRNA molecules per LNP, fraction of empty LNPs, diffusion coefficient (D) and total amount of particles. Correlations between (e) amount of cargo molecules per particle and LNP diffusion coefficient, and (f) total amount of LNPs vs. LNP diffusion coefficient (p < 0.5*, p < 0.001***; n=3).

To determine how the choice of ionizable lipid influences RNA loading capacity, we substituted the standard C12 lipid with four clinically relevant alternatives: MC3, SM-102, ALC-0315, and 7-DOG (**Figure 4a, b**). Ionizable lipids are instrumental for nucleic acid delivery and have progressively evolved to improve delivery efficacy, biodegradability, and safety. In contrast to permanently cationic lipids, ionizable lipids remain neutral at physiological pH, but acquire a positive charge in acidic environments. This pH-responsive behavior enables strong electrostatic interactions with the negatively charged mRNA phosphate backbone during LNP assembly in typically low pH (∼4) buffer environments, followed by reduced cytotoxicity at physiological pH (∼7.4). While all the above-mentioned ionizable lipids share this principle, subtle differences in headgroup chemistry, hydrophobic domain architecture, and ester linkages can influence the efficiency of nucleic acid delivery. For example, C12, a first-generation lipid with a branched hydrophobic core, has shown efficacy *in vitro* but lacks biodegradability. MC3, a second-generation lipid with unsaturated tails and a pKa of ∼6.4, represents a benchmark compound due to its clinical success in siRNA therapeutics. Third-generation lipids SM-102 and ALC-0315, utilized in Moderna’s and Pfizer/BioNTech’s COVID-19 vaccines, respectively, feature ester bonds and hydroxylated tails, enhancing both degradability and potential mRNA affinity. 7-DOG, a newer candidate, is of interest as it has been reported to exhibit low immunogenicity (De Lombaerde et al., 2024; Li et al., 2025).

FCCS analysis revealed differences in average mRNA copy number per LNP across formulations, ranging from about 1 to 5 mRNA molecules per particle, with C12 giving the highest, and MC3 the lowest amount of mRNA per LNP (**Figure 4a**). The fraction of empty LNPs varied between 50% and 65%, highlighting differences in encapsulation efficiency and cargo capacity between the tested lipid types. The diffusion coefficient D ranged from 4 to 6.5 µm²/s (**Figure 4b**), which suggests particles between 75-120 nm in size, considerably larger than the average sizes measured by DLS, which were between 45-70 nm (**Supplementary Table S2**). Our methodology, however, shows the D of mRNA loaded particles, what might explain this difference. While it is known that lipid chemistry influences biological performance, our methodology to determine encapsulation heterogeneity may thus offer overlooked opportunities for formulation improvement (Schober et al., 2024).

Next, we fixed the ionizable lipid to C12, and varied the PEG molar ratio as a widely used strategy to change formulation characteristics. In general, lower PEG content is reported to lead to larger particles, with enhanced biological activity, currently allocated to enhanced endosomal escape properties (Ryals et al, 2020). As seen in (**Figure 4c, d**), increasing the PEG content from 0.5% to 3% consistently increased D values, suggesting the formation of smaller particles with higher PEGylation, as expected. Accordingly, the average mRNA content per LNP decreased with increasing PEG content from about 3.5 tot 5.5 molecules per particle, without affecting the fraction of empty LNPs (**Figure 4c**). At lower PEG levels, reduced steric shielding during self-assembly likely permits greater fusion of nascent LNPs, concentrating the mRNA payload into a smaller population of larger particles. Of note, across the lipid screen, there seems to be a trend between LNP size and mRNA payload, corresponding to the intuitive expectation that larger nanoparticles could encapsulate more cargo (**Figure 4e**). Notably, we also observed a consistent inverse correlation between LNP size and total particle concentration (**Figure 4f**), aligning with the principle that a fixed lipid input results in fewer particles as their size increases. While this relationship appears intuitive, to our knowledge, it has not been quantitatively described in previous studies, highlighting a previously underappreciated aspect of LNP self-assembly. Understanding this fundamental principle is crucial for optimizing LNP formulations, as it offers valuable insights into how lipid input can be efficiently distributed among particles of varying sizes. This insight could have significant implications for the design of LNP-based delivery systems, especially in the context of controlling particle size, stability, and encapsulation efficiency.

Next, we evaluated the impact of N/P ratio of C12 LNPs with 1.5% PEG-lipid. The N/P ratio is defined as the molar ratio of ionizable lipid amines (N) to mRNA phosphates (P), and is expected to have an influence on mRNA integration within LNPs (**Figure 4g, h**). LNPs formulated at N/P = 6 and 10 displayed similar average mRNA content (∼4 to 5 copies per LNP). In contrast, decreasing the N/P ratio to 3 resulted in a significant increase in mRNA payload, with up to ∼16 molecules per particle (**Figure 4g**), alongside a corresponding increase in particle size (**Figure 4h**). This result can be rationalized by a reduced excess of lipids at lower N/P ratios, which may promote the formation of fewer particles (as seen in **Figure 4h**) with denser mRNA packing. These findings align with the work of Li et al. (2022), who also reported improved loading efficiencies at reduced N/P ratios, further supporting the importance of lipid-to-RNA balance in LNP formulations.

To further assess LNP stability, samples were subjected to a 20-hour dialysis against Tris buffer (pH 7.4). For N/P 6, the average mRNA loading and fraction of empty particles remained stable post-dialysis. For N/P 3 and 10, however, notable changes emerged in particle composition after dialysis (**Figure 4g**). This suggests that formulation conditions and post-processing steps, such as dialysis, may induce a so-called composition drift, in line with previous hypotheses (Li et al., 2022). At N/P 3, the average number of mRNA molecules per particle increased, accompanied by a decrease in the fraction of empty particles, which may reflect ongoing particle maturation during solvent exchange, allowing initially partially loaded particles to incorporate mRNA while unstable empty particles are lost. The latter is also reflected by the decrease in total number of particles after dialysis (**Figure 4h**). In contrast, at N/P 10, the average mRNA loading per particle decreased and the fraction of empty particles increased, suggesting partial release of weakly associated mRNA during dialysis, potentially driven by changes in solvent composition and lipid ionization state that destabilize highly loaded particles.

Finally, we compared two widely used LNP production methods for our reference LNP (C12, 1,5% PEG lipid, N/P 6): manual vortex mixing (Wang et al., 2023) and microfluidic mixing using the NanoAssemblr™ Spark™ platform (**Figure 4i, j**). While vortex-mixed LNPs were larger, they exhibited lower mRNA loading than those prepared via microfluidic mixing. This observation deviates from the trend seen in other formulations, where increased particle size typically correlated with higher RNA encapsulation. One potential explanation for this discrepancy is that vortex mixing can result in considerable mRNA loss during the turbulent early stages of particle assembly, with losses reported to reach up to 46.8% (**Supplementary Figure S2**). Consequently, this loss effectively increases the apparent N/P ratio, thereby reducing RNA encapsulation efficiency. Additionally, vortex mixing tends to produce larger, more heterogeneous particles, with a broader polydispersity index (PDI) (D = 2.73 µm^2^/s; PDI = 0.27) compared to the more size-controlled microfluidic method (D = 3.69 µm^2^/s; PDI = 0.14) (**Supplementary Table S2**). Despite differences in particle size and loading efficiency, the fraction of empty particles was similar for both production methods, suggesting that particle size alone does not dictate encapsulation efficiency. These findings emphasize the critical role of formulation method in determining LNP performance, consistent with recent studies highlighting how production conditions can influence organ targeting and in vivo transfection efficiency (Strelkova Petersen et al., 2023).

Both vortex- and microfluidic-prepared LNPs showed a slight but consistent increase in mRNA loading after dialysis, although not significant. While the exact mechanism remains unclear, this observation, along with the N/P variation results, highlights the need for further investigation into the impact of post-processing steps like dialysis on LNP structure and function. Future studies should focus on elucidating the molecular rearrangements during dialysis, particularly how pH changes affect lipid-mRNA interactions and the distribution of loaded versus empty particles.

Finally, we evaluated the effect of buffer composition for LNP preparation, as a recent study suggested that LNPs produced under high sodium citrate concentration conditions exhibit bleb structures that enhance RNA packing (Cheng et al., 2023). As seen in **Figure 5**, LNPs formulated in 300 mM sodium citrate (NaCitr) buffer indeed demonstrated about 3-fold increase in the amount of mRNA per LNP compared to formulations produced in 50 mM NaOAc (**Figure 5a**), accompanied with a decreased total amount of particles (**Figure 5b**). It should be noted however, that for accurate quantification of mRNA encapsulation using FCCS, complete LNP dissociation upon detergent treatment is essential, ensuring that all cargo is released into solution. As demonstrated in **Figure 5c-f**, fluorescence intensity time traces of LNPs formulated in NaCitr retained residual peaks in the mRNA and DiO channel after Triton X-100 treatment, indicative of partial structural integrity of LNPs and incomplete cargo release. These observations point to a formulation-dependent difference in LNP stability, where the higher ionic strength of the NaCitr buffer may promote stronger interactions between the lipid components and the encapsulated mRNA, potentially stabilizing the particle architecture and preventing cargo release compared to NaOAc formulations. Due to incomplete cargo release, the number of mRNA per LNP in NaCitr prepared LNPs likely represents an underestimation, suggesting that the increase in cargo loading might be more substantial than suggested by our FCCS data. In this context, FCCS not only enables measurement of cargo release but also serves as an internal control for assessing formulation-dependent stability and demonstrates the need for formulation-specific validation of dissociation protocols to ensure accurate and reproducible quantification of LNP payloads.

**Figure 5.**
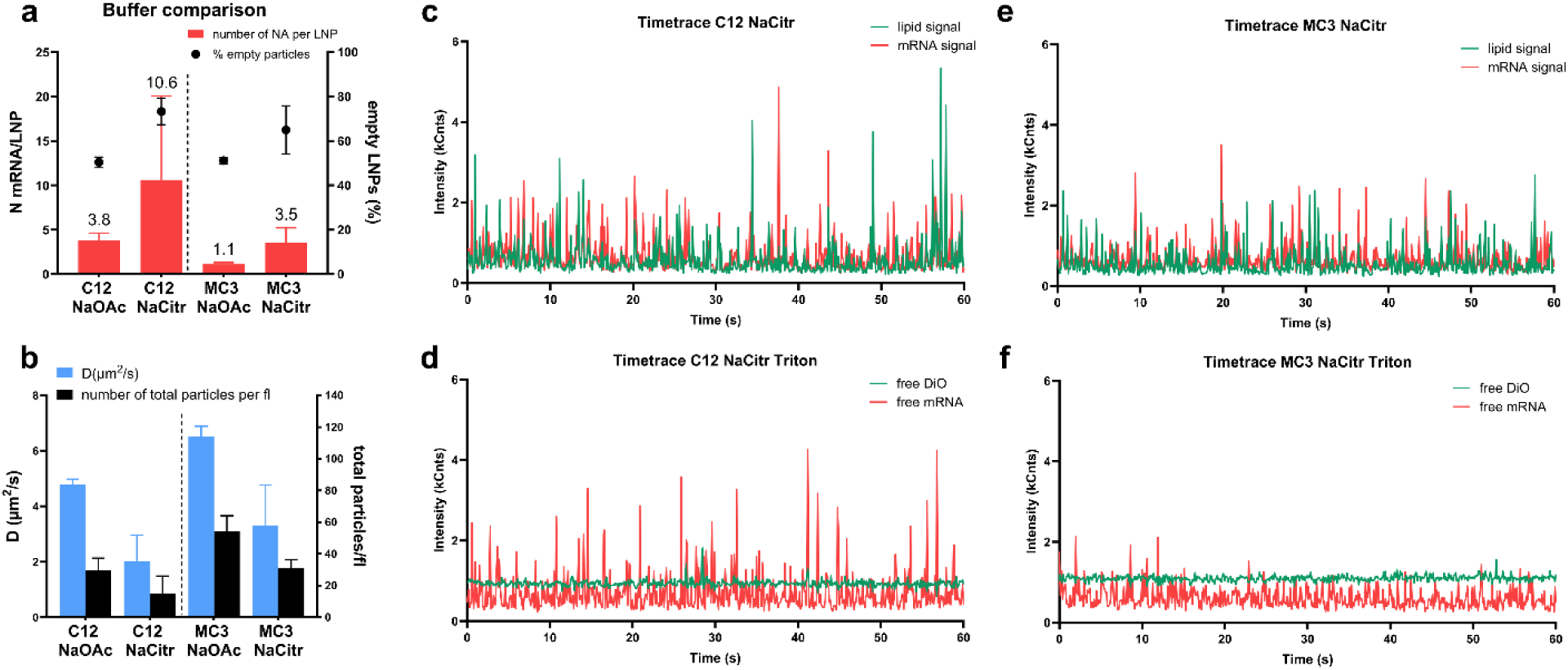
FCCS results for particles formulated with sodium citrate buffer (NaCitr). (a) Number of nucleic acid per particle and fraction of empty particles, and (b) diffusion coefficient (D) and total amount of particles. Time traces for (c) intact C12 LNP and (d) after Triton incubation, and for (e) intact MC3 LNP and (f) after Triton incubation. Black arrows indicate incomplete dissociation, so the data in (a) and (b) are underestimations for the NaCitr samples.

Collectively, these results underscore the importance of precise formulation control in optimizing LNP design for efficient mRNA encapsulation. By systematically evaluating how each parameter affects LNP structure and mRNA payload, our study establishes an essential framework for rational LNP design strategies. Moreover, these insights demonstrate the utility of FCCS resolving subtle formulation-dependent differences, further validating its role as a powerful tool for characterizing complex delivery systems.

### 4. Impact of Nucleic Acid Cargo Type on LNP Loading Capacity

While the previous LNP formulations all focused on mRNA as cargo, this section aims to systematically investigate how nucleic acid properties affect LNP payload capacity. Therefore, we encapsulated a range of cargo molecules, varying in size and strand architecture, using their literature-optimized lipid formulations. Measurements of nucleic acid loading, empty particle fraction, D, and total particle concentration were performed using the same FCCS-based methodology as previously described, enabling direct comparisons across formulations (**Figure 6**).

**Figure 6.**
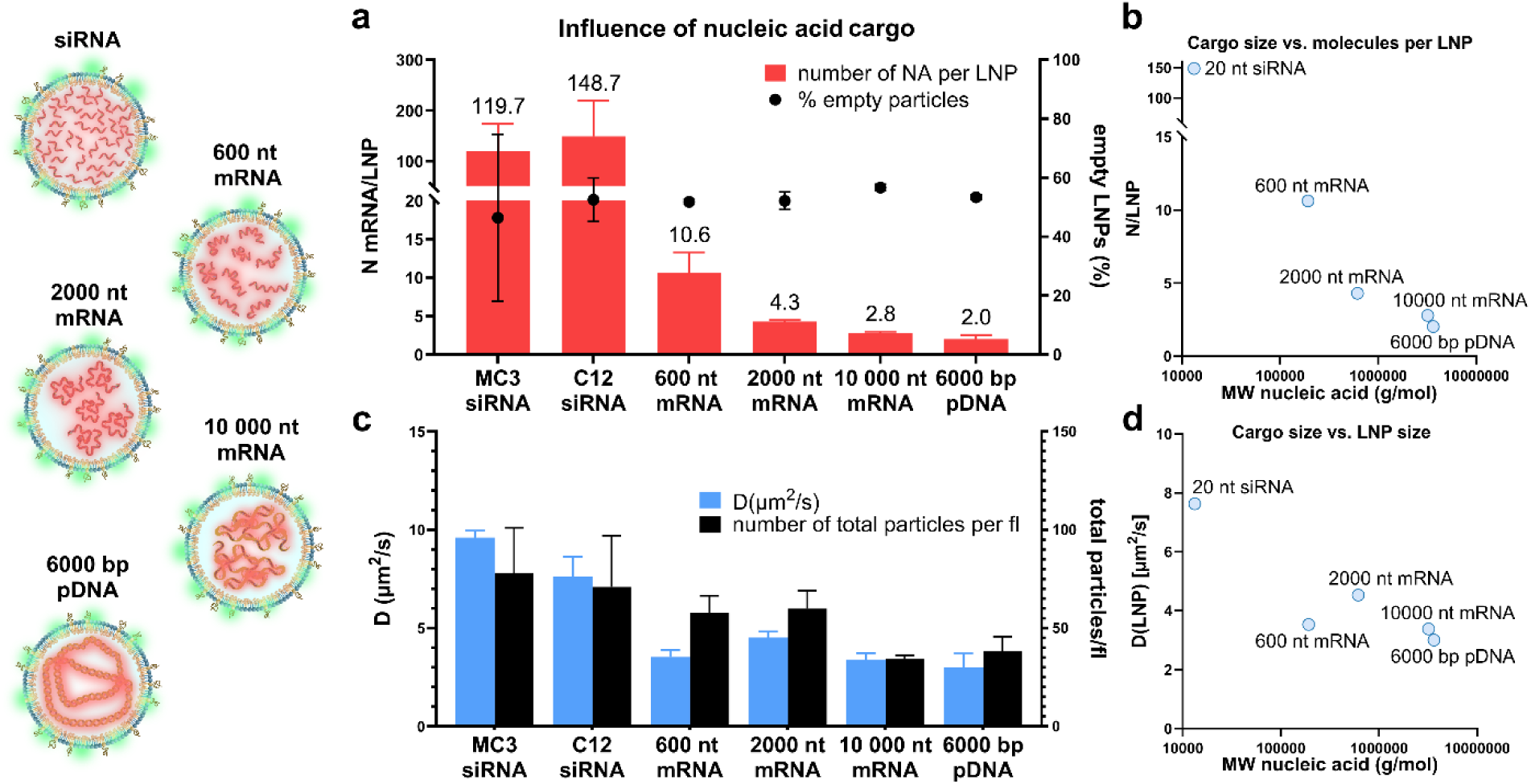
Influence of nucleic acid type on (a) number of molecules per LNP, fraction of empty particles, (c) diffusion coefficient (D) and total amount of particles. Correlations between (b) nucleic acid size (MW) and number of cargo molecules per particle, and (d) nucleic acid size and LNP size when these were encapsulated (n=3).

Cargo molecules were selected to span a broad spectrum of sequence lengths and conformations, from double-stranded siRNA (20 nt) to increasingly larger single-stranded RNAs, including short (600 nt) and mid-length mRNA (2000 nt), self-amplifying RNA (saRNA, 10,000 nt), and finally double-stranded plasmid DNA (pDNA, 6000 bp). When formulations were ranked by increasing cargo size, a clear inverse trend emerged: smaller nucleic acids consistently yielded higher loading per particle, while larger cargos led to fewer molecules per LNP (**Figure 6a, b**). This observation is consistent with fundamental principles of molecular packing. Small, rigid duplexes such as siRNA can be densely packed within the LNP core, leading to about 120 and 150 siRNAs per MC3 or C12 LNP, while larger and structurally more complex cargos, such as mRNA or pDNA, occupy a greater internal volume and impose conformational constraints that limit their packing efficiency. Increasing mRNA size from 600, over 2000 to 10000 nucleotides, for example, resulted in a decrease of number of mRNA per LNP from 10.6, over 4.3 to 2.8 per C12 LNP. Moreover, recent molecular dynamics simulations have revealed that secondary structures in long RNA strands modulate lipid–cargo interactions, further affecting encapsulation efficiency (Gilbert et al., 2024). Alongside the decrease in payload per particle, increasing cargo size also resulted in larger particle diameters and lower total particle concentrations (**Figure 6c**). These effects likely reflect the increased lipid demand required to fully enclose and stabilize bulkier nucleic acid molecules, thereby distributing the available lipid pool across fewer, larger nanoparticles. This size increase is especially pronounced for extended constructs such as saRNA and pDNA, whose bulky structure most likely demands a more substantial lipid envelope to preserve nanoparticle integrity. Remarkably, despite the broad variation in size, strand composition, and payload efficiency, the fraction of empty particles remained relatively constant across all cargo types, except for siRNA formulated in MC3 LNPs, where a larger variation was observed (**Figure 6a**).

Integrating these findings with the lipid composition comparison, these data strongly suggest that particle size and cargo loading are strongly dictated by cargo properties (**Figure 6d**). However, when the cargo molecule remains consistent, such as the mRNA cargo in **Figure 4**, maximizing loading efficiency necessitates a mechanistic understanding of specific lipid selection and formulation parameters. It should be noted that for MC3 siRNA particles, a large spread on the fraction of empty particles was observed (46 ± 28%), due to one outlier with an exceptional high amount of 80% empty particles. When this outlier is excluded, the fraction of empty particles drops to 30 ± 5%, and the number of siRNA per particle decreases to 96 ± 24. While both MC3 and C12 LNPs exhibit comparable particle sizes (MC3 siRNA = 34.06 nm; C12 siRNA = 44.37 nm (**Supplementary Table S2**), these data suggest that siRNA distribution among C12-formulated LNPs is less uniform, with a subset of particles entrapping multiple siRNA molecules while a larger fraction remains empty (about 52%). In contrast, MC3-formulated LNPs demonstrate a more homogeneous distribution of cargo, resulting in fewer empty particles (∼30%) with lower overall siRNA copy numbers per particle. Overall, these results underline FCCS as a powerful tool for elucidating the interplay between nucleic acid properties, lipid composition, and LNP structural organization.

## Discussion

### Methodological Strengths, Limitations, and Opportunities of the FCCS approach

This study establishes dual-color FCCS as a robust, accessible, and quantitative platform for characterizing LNPs. By leveraging simultaneous detection of lipid and RNA signals, our approach allows for direct measurement of critical nanoparticle parameters: the average RNA payload per particle, the proportion of loaded versus empty particles, particle size, and total particle number. These features collectively enable a systematic and mechanistic evaluation of formulation design principles across diverse lipid chemistries and nucleic acid cargos.

To our knowledge, this is the first study to simultaneously quantify RNA payload and the fraction of empty LNPs using a dual-color FCCS configuration. Previous studies have either quantified total RNA payload without accounting for empty LNPs (Gómez-Varela et al., 2021) or assessed co-diffusion patterns without resolving individual loading properties (Sych et al., 2024). More complex strategies, such as the three-color cylindrical illumination confocal spectroscopy (CICS) approach recently reported by Li et al. (2022); (2024), allow for deconvolution of empty particles, loaded particles, and free mRNA and offer payload distribution at single-particle resolution. However, these advanced systems introduce additional challenges, including the need for more complex, triple-laser setups, spectral unmixing, and higher potential for bleed-through artifacts. By contrast, our two-color approach achieves similar ensemble-level insights, readily implementable on a standard confocal microscope, and with reduced sources of interference, offering a pragmatic balance between experimental complexity and analytical resolution. This includes the number of RNA molecules per loaded LNP, the fraction of empty particles, and total number of LNPs, with minimal spectral overlap and without requiring complex triple-laser systems.

Moreover, we introduce a novel internal quality control strategy based on the persistence of co-diffusion signals following chemical disruption. This feature serves as a diagnostic indicator for the completeness of particle disassembly, which is essential for accurate quantification of encapsulated nucleic acid. Using this approach, we uncovered that NaCitr-formulated LNPs were resistant to complete dissociation under standard conditions, leading to a likely underestimation of RNA payload (**Figure 5**). Such findings underscore the utility of FCCS not only as a readout tool but as a formulation-specific assay for disruption efficiency, an often-overlooked but crucial parameter in nanomedicine analysis.

Another strength of the FCCS platform lies in its adaptability. Although single-color FCS can estimate molecular payloads per particle, it cannot distinguish empty from loaded nanoparticles and requires orthogonal assays (e.g., Ribogreen) to correct for free nucleic acid (Zhang et al., 2022). Moreover, single-color FCS is limited in its ability to resolve species such as LNPs and mRNA with only ∼3-fold difference in diffusion coefficients in a two-component fit (Meseth et al., 1999). In contrast, dual-color FCCS enables real-time detection of co-encapsulation events with molecular specificity. For instance, by labeling DiO in the lipid phase and Cy5 on the RNA, we were able to quantify both RNA loading and relative lipid-associated content per LNP (**Figure 3g**). This opens the door to future applications, such as the dual labeling of internal cargos and external ligands to investigate targeting ligand density, protein corona formation, or cargo–surface interaction dynamics for species with similar diffusion coefficients in real time.

Importantly, FCCS offers population-averaged measurements with statistical power, making it highly suited for formulation screening and high-throughput optimization. Although it does not resolve single-particle heterogeneity, its quantitative output can complement more specialized techniques, such as microwell-based single-particle trapping (Kamanzi et al., 2021) or immobilization assays (Münter et al., 2024), to obtain both averaged and particle-specific insights. Such orthogonal strategies could ultimately bridge the gap between ensemble and single-particle resolution, supporting more comprehensive studies of LNP performance.

Despite its advantages, FCCS-based quantification is not without challenges. The technique requires specialized hardware, including a TCSPC module integrated into a confocal microscope, and precise optical alignment to minimize observation volume aberrations and maximize overlap of the two channels. Compared to simpler FCS measurements, dual-color FCCS involves more demanding calibration routines, particularly in fluorophore selection and validation. Fluorophore choice is a central determinant of signal quality and accuracy. Dyes must be bright, photostable, and spectrally distinct, while exhibiting minimal quenching or environmental sensitivity inside the nanoparticle matrix. In this study, we validated our labeling strategy across a relevant concentration range, ensuring linearity under experimental conditions and consistent diffusion coefficients (**Figure 2**). Nonetheless, each new cargo or formulation may require additional optimization to ensure reproducible labeling without perturbing particle integrity.

#### Benchmarking Payload and Particle Distribution

Across a range of tested conditions, our data consistently indicated that individual LNPs encapsulate one to five mRNA molecules. Under specific formulation parameters, namely a reduced PEG-lipid fraction or lower N/P ratios, this number increased to as many as 16 to 20 strands per particle (**Figure 4**). Similar higher numbers (11 strands per particle) were found when LNPs were formulated in high sodium citrate concentrations. These findings align with multiple independent reports, which similarly estimate a range of 2–7 mRNA molecules per LNP using orthogonal methods (Bepperling & Richter, 2023; Carrasco et al., 2021; Gómez-Varela et al., 2021; Li et al., 2022; Liau et al., 2024; Zagato et al., 2018). Complementary evidence for the increased payload due to reduced PEG-lipid fraction or lower N/P ratios was found in a study from Li et al. (2022), who employed the three-colored CICS approach. However, although they support the same directional trends, the magnitude of change was more modest, with fewer particles exceeding high payload counts.

While several studies have addressed mRNA payload per LNP, comparatively few have quantified the fraction of empty particles within a population. Cheng et al. (2023) provided a size-based estimation derived from TEM images, assuming full encapsulation and arriving at an average of ∼30 mRNA molecules per LNP for particles formulated in high-concentration NaCitr buffer. This value likely represents an overestimation, as it presumes the absence of empty particles, a premise inconsistent with the broader literature, which typically reports fewer than ten mRNA molecules per LNP with generally 20-80% empty LNPs. However, our FCCS-based analysis of similarly formulated C12 and MC3 LNPs supports the notion that NaCitr-based formulations may indeed accommodate a higher payload, though caution is warranted in absolute quantification (**Figure 5**). Importantly, many widely used techniques, such as DCAU (Bepperling & Richter, 2023), or SEC-MALS (Liau et al., 2024), do not intrinsically differentiate between loaded and empty LNPs and often rely on parallel analysis of empty particle standards to estimate payload, limiting their applicability for heterogeneous samples.

Only a limited number of studies directly assessed the empty particle fraction. Sych et al. (2024) used FCCS-based peak analysis, excluding correlation curve fitting, and reported ∼60–70% empty particles. In contrast, Münter et al. (2024) used colocalization microscopy on surface-fixed LNPs and observed a significantly lower empty fraction (∼20%). Notably, their protocol involved additional purification steps such as diafiltration and washing, which may have reduced free or sub-loaded particles. Geng et al. (2023) further demonstrated that implementing a two-step tangential flow filtration protocol significantly reduced empty LNP content (to ∼10–30%) and improved *in vitro* transfection outcomes. Together, these findings, including ours, reinforce the necessity of quantifying the empty particle fraction as a distinct and influential parameter in LNP design. Until recently overlooked, this variable may have significant implications for therapeutic consistency and efficiency. In this study, we demonstrate that FCCS provides a direct and sensitive means to quantify this parameter, enabling the simultaneous detection of both loaded and empty LNPs within heterogeneous populations.

In addition to payload quantification, our data reveal a correlation between LNP size and mRNA content (**Figure 4e**) and total particle number (**Figure 4f**), where larger LNPs seem to contain more mRNA per particle and less particles/fl. This seems to align with simplified models that estimate loading based on molecular weight or geometric scaling alone (Bepperling & Richter, 2023; Carrasco et al., 2021; Cheng et al., 2023; Cui et al., 2022; De Peña et al., 2024; Liau et al., 2024; Yanez Arteta et al., 2018).

Beyond mRNA, LNPs are increasingly being explored for the delivery of a broader range of nucleic acid cargo, including small siRNA and large pDNA. Our results also show a clear correlation between nucleic acid size and both LNP diameter and the number of cargo molecules encapsulated per particle (**Figure 6**). While this observation aligns with intuitive expectations, few studies have systematically quantified cargo content across such a wide size range. Only a limited number of studies to quantify pDNA loading per particle are available. Gómez-Varela et al. (2021) and Zagato et al. (2018) reported approximately 5 and 6 pDNA molecules per lipoplex, respectively, using constructs around 3000 bp. For a larger construct of 5800 bp, an average of 3 pDNA molecules per liposome was observed (Zagato et al., 2018). Our measurements revealed a similar average of 2 pDNA molecules per particle, placing our findings within the same range. Importantly, liposomes, due to their aqueous core and bilayer structure, are inherently more suited for encapsulating large, high-molecular-weight cargos such as pDNA. In contrast, LNPs are optimized for the dense packing of smaller nucleic acids, such as mRNA or siRNA, within compact, non-lamellar cores (Hald Albertsen et al., 2022). The spatial and topological constraints imposed by these core structures inherently limit the efficiency with which LNPs can accommodate extended DNA constructs.

For siRNA, we observed significantly higher per-particle loading compared to mRNA, broadly in the same range as previous reports, where for example Kamanzi et al. (2021) documented 100–200 siRNA molecules per KC2 LNP, and Li et al. (2024) reported 10.8–93.5 siRNA molecules per MC3 LNP across varying PEG contents (0.5–4.5%). However, the considerable variation across studies underscores the sensitivity of siRNA loading to formulation parameters, setting the stage for a more detailed exploration of how cargo size impacts resolution in LNP optimization. In our study, siRNA-loaded MC3 LNPs exhibited markedly fewer empty particles (∼30%) compared to mRNA-loaded LNPs (50–70%), a trend consistent with previous reports regarding siRNA (Li et al., 2024) and mRNA (Li et al., 2022), respectively. Together, these data further emphasize the importance of considering cargo-specific properties when designing and evaluating nanoparticle formulations.

A critical next step in LNP research is establishing robust correlations between the average mRNA copy number per particle and actual transfection outcomes. While many studies explore diverse lipid compositions and formulation conditions, the resulting biological effects often vary widely, underscoring the need for standardized, predictive metrics. Recent efforts, such as single-cell analyses of mRNA delivery kinetics, attempt to bridge the gap between particle formation and protein expression (Reiser et al., 2019). However, drawing direct, quantitative links remains challenging due to both technical limitations and the inherent variability in cellular and particle behavior. Notably, high encapsulation efficiency, long presumed to correlate with better transfection performance, has recently been questioned. For example, Carrasco et al. (2021) observed an inverse relationship between encapsulation efficiency and in vitro potency at low N/P ratios. They suggested that excessive payload can alter particle protonation behavior and impair endosomal escape, indicating that mRNA content alone may not predict delivery success. These findings suggest that loading efficiency alone cannot predict delivery success and highlight the importance of evaluating the functional consequences of particle composition. By enabling direct, quantitative insights into LNP heterogeneity, FCCS provides a foundational tool to unravel how structural features translate into biological performance, ultimately supporting more rational and effective nanomedicine design.

## Conclusions

This work establishes dual-color FCCS as a robust and quantitative high-resolution approach for dissecting the structural and compositional complexity of LNPs. Unlike conventional bulk techniques, FCCS enables simultaneous measurement of particle size, nucleic acid payload, and the fraction of empty versus loaded particles, providing detailed insights into LNP heterogeneity at the ensemble level. Systematic evaluation across a range of clinically relevant ionizable lipids, formulation variables, and nucleic acid cargos, we identified critical determinants of mRNA loading efficiency and particle composition, including the strong impact of PEG content and N/P ratio. Notably, FCCS reveals that a substantial fraction of LNPs remain empty (up to 70%), a frequently overlooked variable that may impact therapeutic performance and formulation reproducibility.

By extending this platform to siRNA and pDNA, we showed that cargo size critically modulates particle size, loading efficiency, and particle count. Importantly, high RNA payload per particle does not always correlate with reduced empty fractions or enhanced delivery potential, emphasizing the need for holistic, mechanistic characterization. Taken together, our findings establish FCCS, with its high sensitivity, analytical flexibility and practical accessibility, as both an analytical and conceptual framework for rational LNP design, delivering mechanistic insights that will allow to link nanocarrier structure to functional performance. As RNA therapeutics advance toward increasingly complex and diversified delivery platforms, FCCS emerges as a versatile and scalable tool for guiding translational innovation.

## Acknowledgements

We thank the Ghent Light Microscopy (GLiM) CORE at Ghent University (Belgium) for the use of the FCCS set-up and support of the basic F(C)CS analysis. The Research Foundation Flanders is acknowledged for project funding (grant number G072926N) and the fellowship of HV (grant number 11A6320N) and JV (grant number 1SAF227N).

---

**Table S1.** Lipid compositions and formulation parameters of LNPs used in this study. Each formulation is defined by the type of nucleic acid cargo, ionizable lipid, helper lipid, cholesterol, and DMG-PEG component. Molar percentages of individual lipids are indicated in parentheses. The N/P ratio reflects the molar ratio of ionizable amines to nucleic acid phosphates. Dialysis conditions are specified where applicable.

| **Name** | **Cargo** | **Ionizable lipid** | **Helper lipid** | **Cholesterol** | **DMG-PEG** | **N/P ratio** | **Dialysis** |
|---|---|---|---|---|---|---|---|
| **C12<br>(DSPC)<br>(1.5% PEG)<br>(SPARK)<br>(2000 nt mRNA)** | mRNA | C12-200<br>(50) | DSPC<br>(10) | (38.5) | (1.5) | 6 | No/Yes |
| **DOPE** | mRNA | C12-200<br>(50) | DOPE<br>(10) | (38.5) | (1.5) | 6 | No |
| **MC3** | mRNA | MC3<br>(50) | DSPC<br>(10) | (38.5) | (1.5) | 6 | No |
| **SM-102** | mRNA | SM-102<br>(50) | DSPC<br>(10) | (38.5) | (1.5) | 6 | No |
| **ALC-0315** | mRNA | ALC-0315<br>(50) | DSPC<br>(10) | (38.5) | (1.5) | 6 | No |
| **7-DOG** | mRNA | 7-DOG<br>(50) | DSPC<br>(10) | (38.5) | (1.5) | 6 | No |
| **0.5% PEG** | mRNA | C12-200<br>(50) | DSPC<br>(10) | (39.5) | (0.5) | 6 | No |
| **3% PEG** | mRNA | C12-200<br>(50) | DSPC<br>(10) | (37) | (3) | 6 | No |
| **NP3** | mRNA | C12-200<br>(50) | DSPC<br>(10) | (38.5) | (1.5) | 3 | No/Yes |
| **NP6** | mRNA | C12-200<br>(50) | DSPC<br>(10) | (38.5) | (1.5) | 6 | No/Yes |
| **NP10** | mRNA | C12-200<br>(50) | DSPC<br>(10) | (38.5) | (1.5) | 10 | No/Yes |
| **vortex** | mRNA | C12-200<br>(50) | DSPC<br>(10) | (38.5) | (1.5) | 6 | No/Yes |
| **MC3 siRNA** | siRNA<br>20 nt | MC3<br>(50) | DSPC<br>(10) | (38.5) | (1.5) | 6 | No |
| **C12 siRNA** | siRNA<br>20 nt | C12-200<br>(50) | DSPC<br>(10) | (38.5) | (1.5) | 6 | No |
| **600 nt mRNA** | mRNA<br>600 nt | C12-200<br>(50) | DSPC<br>(10) | (38.5) | (1.5) | 6 | No |
| **10 000 nt saRNA** | saRNA<br>10 000 nt | C12-200<br>(50) | DSPC<br>(10) | (38.5) | (1.5) | 6 | No |
| **6000 bp pDNA** | pDNA<br>6000 bp | KC2<br>(50) | DOPC<br>(10) | (38.5) | (1.5) | 6 | No |
| **100%** | 100% Cy5-labeled mRNA | C12-200<br>(50) | DSPC<br>(10) | (38.5) | (1.5) | 6 | No |
| **80%** | 20% unlabeled mRNA | C12-200<br>(50) | DSPC<br>(10) | (38.5) | (1.5) | 6 | No |
| **60%** | 40% unlabeled mRNA | C12-200<br>(50) | DSPC<br>(10) | (38.5) | (1.5) | 6 | No |
| **40%** | 60% unlabeled mRNA | C12-200<br>(50) | DSPC<br>(10) | (38.5) | (1.5) | 6 | No |
| **20%** | 80% unlabeled mRNA | C12-200<br>(50) | DSPC<br>(10) | (38.5) | (1.5) | 6 | No |

**Table S2.** Physicochemical characterization of LNP formulations by DLS. Data include diffusion coefficient (D), hydrodynamic diameter as size, polydispersity index (PDI), and surface potential, as reported by the instrument. All measurements were performed at pH 7.4 and 25°C.

| **Name** | **D<br>(µm<sup>2</sup>/s)** | **Size<br>(nm)** | **Polydispersity index (PDI)** | **Zèta potential<br>(mV)** |
|---|---|---|---|---|
| **C12<br>(DSPC)<br>(1.5% PEG)<br>(SPARK)<br>(2000 nt mRNA)** | 3.69<br>(±0.16) | 65.34<br>(±6.49) | 0.14<br>(±0.03) | 2.83<br>(±0.60) |
| **DOPE** | 3.04<br>(±0.02) | 76.77<br>(±3.67) | 0.19<br>(±0.01) | 2.43<br>(±0.81) |
| **MC3** | 3.56<br>(±0.06) | 47.96<br>(±18.10) | 0.25<br>(±0.01) | -2.37<br>(±1.02) |
| **SM-102** | 4.55<br>(±0.15) | 58.05<br>(±5.89) | 0.17<br>(±0.01) | 0.77<br>(±0.68) |
| **ALC-0315** | 4.83<br>(±0.01) | 69.90<br>(±3.34) | 0.11<br>(±0.01) | -4.20<br>(±1.05) |
| **7-DOG** | 4.87<br>(±0.01) | 47.24<br>(±0.27) | 0.21<br>(±0.00) | 1.08<br>(±0.41) |
| **0.5% PEG** | 2.89<br>(±0.07) | 69.82<br>(±10.80) | 0.26<br>(±0.00) | 3.12<br>(±0.75) |
| **3% PEG** | 5.33<br>(±0.15) | 65.04<br>(±1.79) | 0.09<br>(±0.00) | 0.20<br>(±0.28) |
| **NP3** | 3.85<br>(±0.03) | 82.44<br>(±7.44) | 0.14<br>(±0.03) | 1.29<br>(±0.60) |
| **NP6** | 4.51<br>(±0.06) | 68.29<br>(±1.11) | 0.17<br>(±0.00) | 3.43<br>(±0.32) |
| **NP10** | 5.10<br>(±0.11) | 59.10<br>(±2.02) | 0.17<br>(±0.01) | 7.68<br>(±0.32) |
| **vortex** | 2.73<br>(±0.01) | 55.37<br>(±8.97) | 0.27<br>(±0.01) | 6.21<br>(±0.55) |
| **MC3 siRNA** | 3.87<br>(±0.00) | 34.06<br>(±16.44) | 0.33<br>(±0.01) | -0.17<br>(±0.97) |
| **C12 siRNA** | 5.72<br>(±0.09) | 44.37<br>(±0.31) | 0.23<br>(±0.01) | 7.79<br>(±0.49) |
| **600 nt mRNA** | 3.93<br>(±0.08) | 69.33<br>(±1.96) | 0.22<br>(±0.04) | 6.25<br>(±0.29) |
| **10 000 nt saRNA** | 4.69<br>(±0.04) | 70.03<br>(±2.02) | 0.12<br>(±0.01) | 6.40<br>(±0.23) |
| **6000 bp pDNA** | 2.69<br>(±0.10) | 54.83<br>(±2.02) | 0.37<br>(±0.04) | -4.93<br>(±0.91) |
| **100%** | 2.41<br>(±0.11) | 65.43<br>(±20.11) | 0.25<br>(±0.02) | 1.78<br>(±0.45) |
| **80%** | 3.58<br>(±0.41) | 48.90<br>(±10.94) | 0.27<br>(±0.02) | 4.58<br>(±1.81) |
| **60%** | 4.69<br>(±0.34) | 51.02<br>(±3.82) | 0.25<br>(±0.04) | 6.99<br>(±1.32) |
| **40%** | 2.61<br>(±0.03) | 82.63<br>(±2.97) | 0.29<br>(±0.04) | 5.30<br>(±1.63) |
| **20%** | 2.70<br>(±0.12) | 67.09<br>(±1.02) | 0.38<br>(±0.09) | 5.38<br>(±0.61) |

**Figure S1.**
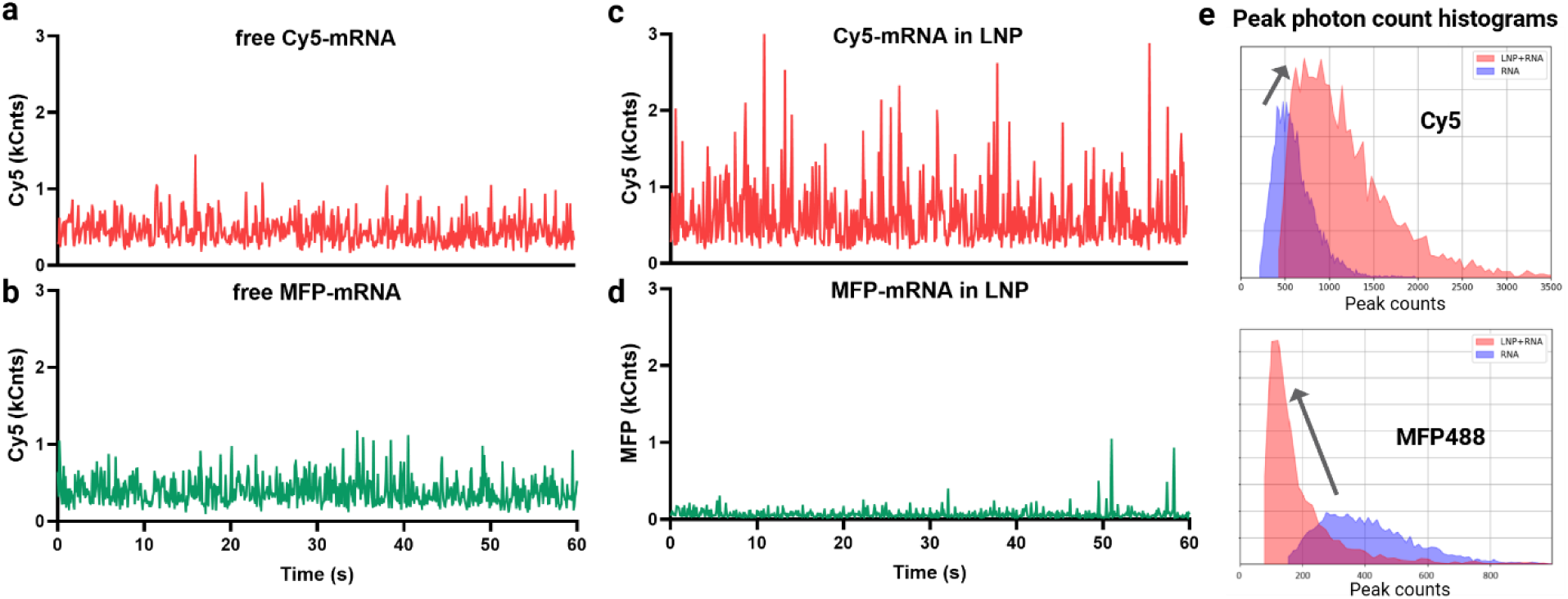
Comparison of time traces for (a) free Cy5-labeled mRNA, (b) free Mirus Fluorescent Protein (MFP)-labeled mRNA, (c) Cy5-labeled mRNA encapsulated in an LNP, and (d) MFP-labeled mRNA encapsulated in an LNP. (e) While for Cy5-labeled mRNA, fluctuations are bigger when encapsulated in an LNP, MFP-labeled mRNA shows the opposite trend, indicative of quenching in the local LNP environment.

**Figure S2.**
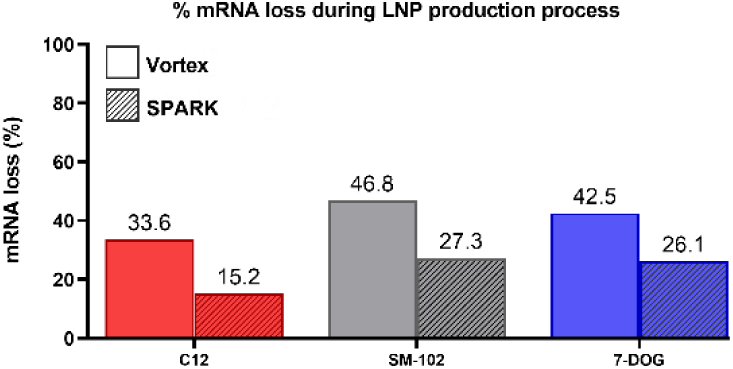
Fraction of mRNA loss during LNP production process of C12-,SM-102-, and 7-DOG-based LNPs via manual vortex mixing and microfluidic mixing (SPARK).

